# Extracellular heme exacerbates lung inflammation during NL-63 coronavirus pneumonia

**DOI:** 10.64898/2026.12.03.771241

**Authors:** Ganlin Qu, Felipe T. Lima, Arantxa V Lazarte, Matthew A. Schaller, Borna Mehrad

## Abstract

Lung hemorrhage is a common finding in autopsies of patients who died from COVID-19. Intra-alveolar hemorrhage and hemolysis result in the release of extracellular heme, which can mediate inflammation and oxidative damage and further promote lung injury, but the role of extracellular heme in coronavirus pneumonia has not been investigated to date. Like SARS-CoV-2, the endemic human coronavirus NL63 uses the angiotensin-converting enzyme-2 for cellular entry but typically causes a mild respiratory infection. We used experimental infections with this virus in ex vivo human lung tissue and in mice transgenic for human ACE2 receptor on epithelial cells to test the hypothesis that extracellular heme worsens lung injury in coronavirus pneumonia. We found that, during ex vivo infection of human lung tissues, exposure to heme resulted in lower expression of interferon-stimulated genes and higher expression of IL-1β. In the context of the in vivo murine model, intra-pulmonary administration of heme to infected animals resulted in higher expression of inflammatory cytokines, greater alveolar barrier disruption, and higher lung viral burden. Taken together, these data indicate that extracellular heme is sufficient to worsen the extent of lung inflammation in this coronavirus respiratory infection.

## Introduction

Coronaviruses are single-stranded RNA viruses that infect warm-blooded animals. To date, seven species of coronaviruses have been identified to infect humans: the four endemic strains — human coronaviruses (HCoV) 229E, OC43, NL63, and HKU1 – circulate seasonally, typically causing mild respiratory infections. In contrast, three novel strains – severe acute respiratory syndrome coronavirus-1 (SARS-CoV-1), Middle East respiratory syndrome coronavirus (MERS-CoV), and SARS-CoV-2 – emerged in the last two decades from zoonotic sources and have resulted in deadly outbreaks of pneumonia and acute respiratory distress syndrome (ARDS). Understanding the drivers of disease severity in coronavirus infections is important, both for the currently circulating species and for future coronavirus species that succeed in the jump to human hosts [1].

ARDS is a clinical syndrome that results from the disruption of the alveolar epithelial-endothelial barrier, the large and delicate surface that separates the air in the alveoli and blood in the lumen of adjacent capillaries, across which gas exchange occurs [2]. Regardless of its cause, ARDS can cause hemorrhage into the alveolar lumen due to the disruption of this barrier [3]. Consistent with this, autopsy series of patients who died of COVID-19 ARDS have shown hemorrhagic pneumonia to be a common finding [4]. Tissue hemorrhage is followed by the breakdown of extravascular red blood cells and release of damage-associated molecular patterns, the most prominent of which is extracellular labile heme [5]. Extracellular heme can activate innate immune responses via several mechanisms, including TLR4 signaling, NLRP3 activation, and complement activation [5]. Heme can also bind coronaviruses directly [6] and, as a substrate for heme oxygenase-1, can activate anti-inflammatory mechanisms [7]. To our knowledge, the intersection of the effects of extracellular heme and coronavirus pneumonia has not been investigated to date.

HCoV-NL63 is an endemic human coronavirus that, like SARS-CoV-1 and SARS-CoV-2, uses the human angiotensin-converting enzyme 2 (hACE2) for cellular entry [8, 9]. HCoV-NL63 typically causes mild upper respiratory infections in humans, and less commonly, pneumonia [10]. Since HCoV-NL63 infections are mild, we used experimental infections with this virus in *ex vivo* human lung tissue and in mice transgenic for human ACE2 to test the hypothesis that extracellular heme worsens lung injury in coronavirus pneumonia.

## Materials and Methods

### Viral propagation and quantification

HCoV-NL63 (BEI Resources, Bethesda, Maryland, USA) was propagated in 70% confluent LLC-MK2 cells (American Type Culture Collection, Manassas, Virginia, USA) in Eagle’s minimum essential medium (American Type Culture Collection), supplemented with 10% fetal bovine serum (FBS) (Cytiva, Marlborough, Massachusetts, USA) and 1% penicillin-streptomycin (BioWhittaker, Lonza, Thermo Fisher Scientific, Waltham, Massachusetts, USA) for 6 to 8 days at 34°C in 5% CO_2_ until cytopathic effects were detected.

The median tissue culture infectious dose (TCID50) of HCoV-NL63 was calculated as follows: 3×10^5^ LLC-MK2 cells were seeded in 96-well-plates per well and cultured at 37°C in 5% CO_2_ one day before viral inoculation. The viral stock was serially diluted 10-fold in viral inoculation media, composed of advanced Dulbecco’s Modified Eagle Medium (Thermo Fisher Scientific) supplemented with 2% HyClone defined low IgG FBS (Cytiva, Marlborough, Massachusetts, USA), 1% penicillin-streptomycin, and 1% L-alanyl-L-glutamine dipeptide (GlutaMAX, Thermo Fisher Scientific). Confluent LLC-MK2 cells were inoculated with 100 µL of diluted viral stock per well and incubated for 2 hours at 34°C in 5% CO_2_ with gentle shaking every 15 min, after which another 100 µL inoculation media was added. After 7 days, media were aspirated, and cells were fixed in 100 µL 5% formalin (Millipore-Sigma, Burlington, Massachusetts, USA) in PBS for 1 hour. After aspiration, cells were stained with 50 µL 0.1% crystal violet (Sigma) in 70% ethanol for 15 min, then washed with PBS, allowed to dry, and wells with cytopathic effects were enumerated. Spearman–Kärber method [11] was used for TCID50 calculation.

### Human lung microtissue infection

Human lung tissues were collected from patients undergoing lung resection surgery and processed and cryopreserved, as previously described [12, 13]. The demographic and clinical information on the donors is provided (Supplemental Table 1). Cryopreserved microtissues were thawed at 37°C for 5 min, placed in low attachment U-bottom 96 well plate (Corning, New York, USA), hydrated with PBS for 30 min at 37°C, washed in PBS, and then placed at 20-30 microtissues per well in 200 µL lung tissue culture medium, composed of 2x bronchial epithelial cell growth medium (Lonza Biosciences, Walkersville, Maryland, USA) diluted 1:1 with phenol-red-free Dulbecco’s Modified Eagle Medium (Thermo Fisher Scientific), and supplemented with 10% FBS. Lung samples were infected with NL63 (at TCID50 5.6 x 104) for 2 days at 37°C in 5% CO2, in lung tissue culture medium, with or without heme (Sigma) at a final concentration of 10 µM (≈ 1/1000 of the blood concentration of heme), for the last 12 or 24 hours. The control group was cultured in 200 µL lung tissue culture media without HCoV-NL63 or heme.

### Animals, in vivo procedures, and sample collections

Mice transgenic for the human ACE2 receptor under control of the human keratin-18 promoter on C57BL/6J background (formal nomenclature B6.Cg-Tg(K18-ACE2)2Prlmn/J, hereafter K18-hACE2) were purchased (strain 034860, Jackson Laboratories, Bar Harbor, Maine), and propagated in a specific-pathogen free vivarium. Age- and sex-matched 7-10-week-old animals were used in experiments under institutionally approved protocols. Animals were intranasally inoculated with 30 µL HCoV-NL63 (at TCID50 1.8 × 10^8^) in inoculation media twice at 12 hours intervals at day 0, under brief isoflurane anesthesia. In some experiments, animals were given 35 µL of 2.4 µM filter-sterilized hemin in PBS (equivalent to the heme content of <1% of mouse blood) or an equal volume of vehicle intranasally. Bronchoalveolar lavage (BAL), lung harvest, and histology were performed as previously described [14, 15]. BAL fluid was centrifuged at 400 g for 5 minutes at 4°C, supernatant was collected for protein measurements, and cell pellet was resuspended in PBS.

### Flow cytometry, ELISA, RNA extraction, and real-time PCR

For flow cytometry, cells were enumerated on a hemocytometer, then stained with a viability dye (Zombie Aqua, BioLegend, San Diego, California, USA), then Fc block (anti-CD16/CD32), followed by staining with antibodies against targeted cellular surface markers: anti-CD45–PerCP (clone 30-F11) and anti-CD11b–FITC (clone M1/70) from BD Biosciences; anti-Ly6G-brilliant violet 605 (clone 1A8) and anti-CD64-PE (clone X54-5/7.1) from Biolegend; and anti-MHC II-eFluor 450 (clone M5/114.15.2) from eBioscience. Data was collected on a CytoFLEX LX Flow Cytometer (Beckman Coulter, Brea, California, USA), and analyzed using FlowJo software (version 9.0, BD Biosciences).

Commercial enzyme-linked immunosorbent assays were used to measure the concentrations of albumin (Crystal Chem, Elk Grove Village, Illinois, USA). Mouse TNF-α ELISA kit, Mouse IL-1β ELISA kit, and Mouse IL-6 ELISA kit (Invitrogen, Waltham, Massachusetts, USA) were used to measure the cytokines content in the BAL. RNA extraction was performed using a commercial kit (RNeasy Plus Mini Kit, Qiagen, Germantown, Maryland, USA), followed by reverse transcription (qScript cDNA Supermix, QUANTAbio, Beverly, Massachusetts, USA). Real-time PCR was performed by using iTaq Universal SYBR Green Supermix (1725124; BioRad) with predeveloped primers for IL-6 (catalog #: Hs00174131_m1; Applied Biosystems), IFN-β (catalog #: Hs01077958_s1, Applied Biosystems), TNF (catalog #: qHsaCED0037461, SYBR Green), and designed primers (sequence listed in Supplemental Table 2) (Integrated DNA Technologies [IDT], San Diego, USA). Housekeeping gene PPIA (IDT, San Diego, USA) was used to calculate ΔΔ Ct for each target gene expression.

### Data presentation and statistical analysis

All experiments were performed at least twice, and combined data are presented. Data were analyzed in Prism software (version 10.2 for macOS; GraphPad, Boston, Massachusetts, USA). Differences in cytokine expression between treatment groups were compared using the ratio paired t test. Changes in values over time were assessed using serial one-way ANOVA or Friedman test. Comparison between ≥3 groups were performed using Kruskal-Wallis one-way ANOVA with Dunn’s multiple comparison test. Comparison between two groups over time was performed using two-way ANOVA. Probability values less than 0.05 were considered statistically significant.

### Study approvals

The human samples were collected under a protocol approved by the University of Florida Institutional Review Board after written informed consent was received from participants. Samples were collected between March 2020 and April 2023. The animal studies were performed under a protocol approved by the Institutional Animal Care and Use Committee at the University of Florida.

## Results

### Heme downregulates interferon regulated genes during NL63 infection of human lung tissue

We began by assessing ex vivo infection with HCoV-NL63 infection in human lung microtissues in the presence or absence of heme (Figure 1A). Similar to the human coronaviruses HCoV-OC43 and SARS-CoV-2 [13], cryopreserved human lung microtissues from different donors were readily infected with NL63, with different hosts displayed markedly variability in expression of viral nuclear capsid genes (Figure 1B). Exposure of the lung tissues to heme for the last 12h or 24h of the infection did not affect the transcription of viral nuclear capsid genes (Figure 1B), but resulted in lower transcription of the interferon-stimulated genes ISG20, OASL, and GBP1 (Figure 1C-D), whereas expression of interferon-stimulated genes was unaffected by heme in uninfected lung microtissues (Supplemental Figure 1). Unexpectedly, the transcription of IL-1β was attenuated in NL63-infected (as compared to uninfected) tissues, an effect that was reversed by exposure to heme (Figure 1D). In contrast, TNF and IL-6 expression in infected tissues was similar to uninfected tissues and were unaffected by heme.

**Figure 1.**
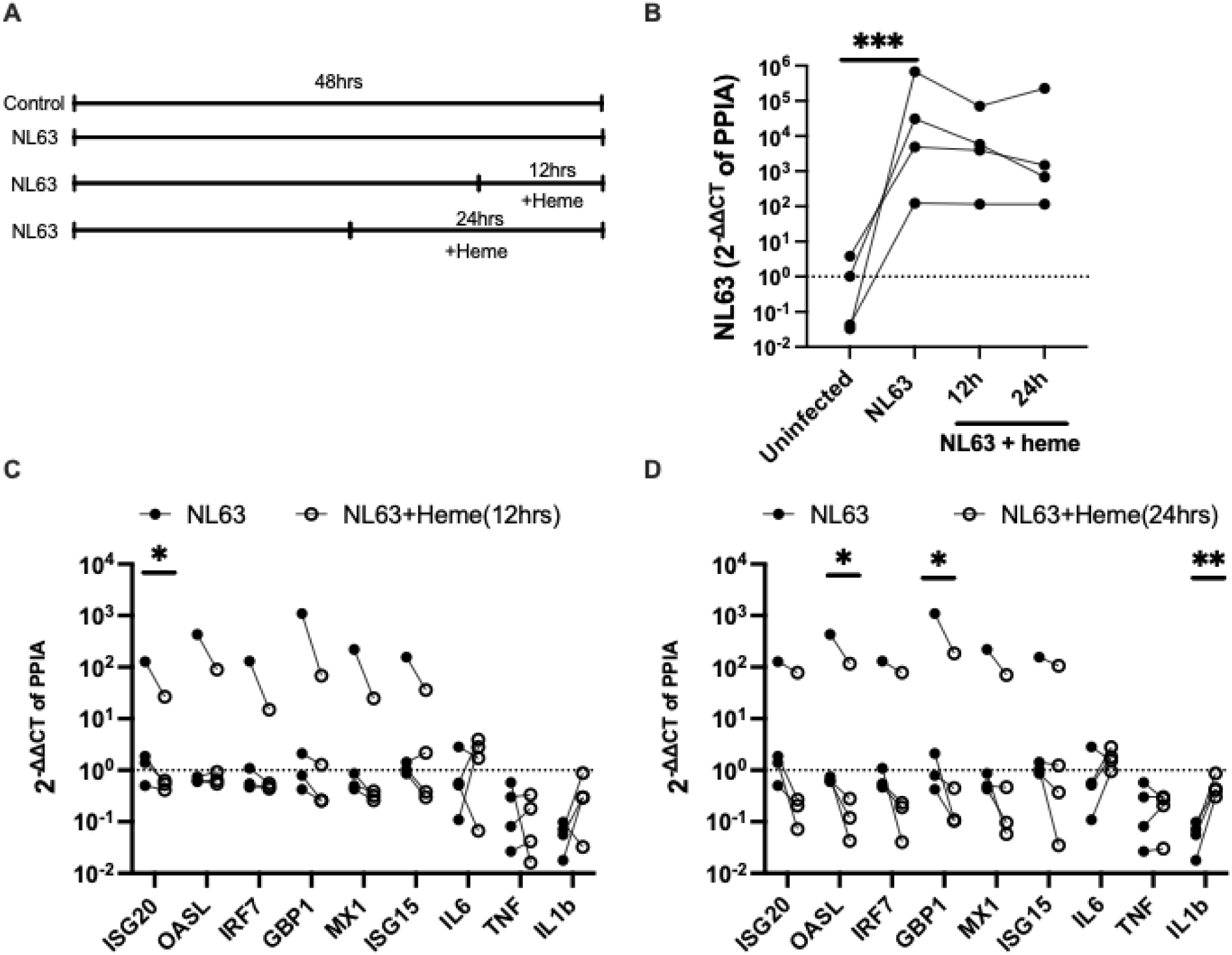
Human lung tissue infection with NL63 and heme ex vivo. Human lung tissue was infected by NL63 and monitored for 48h with or without addition of heme (10µM) during the last 12 hours or 24 hours (A). Expression of Recombinant N protein of NL63 (B) and inflammatory genes (C and D) in lung biopsies during viral infection with different time lengths of heme treatments. Gene expressions were normalized to uninfected lung tissue cultured for 2 days in media alone. Each line presents a donor. All of the treatments were performed duplicates. Ratio paired t-test were used for data analysis * and ** denote p values of <0.05 and <0.01 respectively.

### Characterization of HCoV-NL63 infection in K18-hACE2 transgenic mice

In order to determine the effect of heme on the infection in the K18-hACE2 transgenic murine model, we began by characterizing the infection. We found that intranasal delivery of HCoV-NL63 to mice transgenic for the human ACE2 receptor on epithelial surfaces, resulted in the lung transcription of the HCoV-NL63 nucleocapsid gene on days 2 and 4 of infection that had resolved by day 6 days of viral infection (Figure 2A). Consistent with this, infected mice displayed a small and transient weight loss (Supplementary Figure 2). Histologic examination of lungs on day 4 of infection showed loss of ciliated cells and cytopathic changes in the airway epithelium, and minor thickening of alveolar septae (Figure 2B). We found time-dependent upregulated transcription of TNF, IL-1, and IL-6, as well as type 1 interferon and interferon-regulated genes Mx1 and Isg15, that peaked on day 6, coinciding with viral clearance (Figure 2C). These data indicate that NL63 is capable of infecting and propagating in the lungs of K18-hACE2 mice, resulting in a mild and self-limited lower respiratory tract infection.

**Figure 2.**
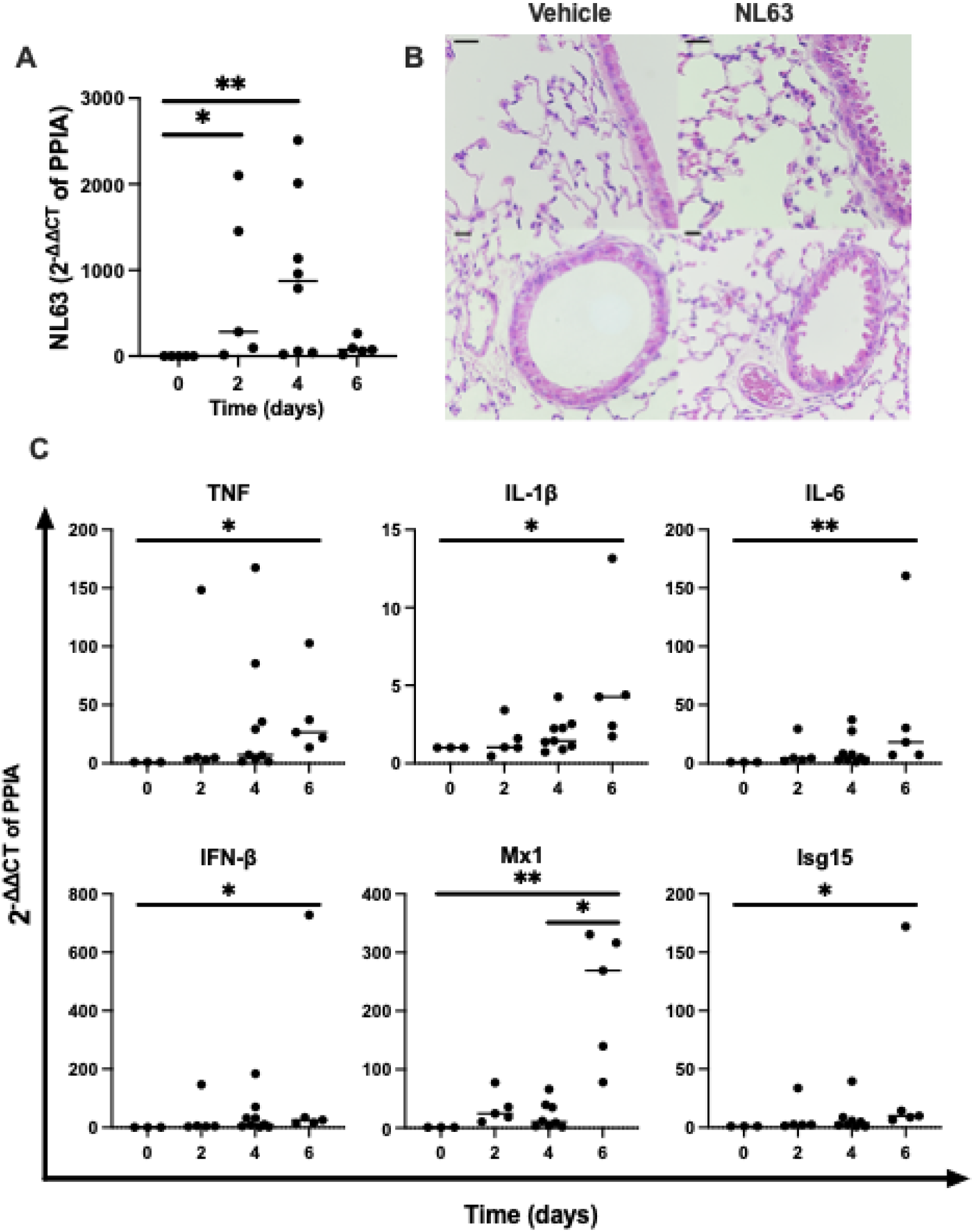
Development of K18-hACE2 mice infected with HCoV-NL63. K18-hACE2 mice were intranasally infected with NL63. (A) Relative expression of viral nucleocapsid gene (N-gene) over time. (B) H&E stained micrographs of lungs of animals, 4 days after challenge with intranasal vehicle (left) and NL63 (right). Upper and lower panels show a large and a small airway with adjoining alveoli, respectively. Original magnification 400x; scale bars are 20µm long. (C) Relative expression of indicated inflammatory genes and type 1 interferon genes in the lung tissue, normalized to the uninfected animal group, showed in a time dependent manner. Values represent mean ± SEM of n = 3-9 animals per time point or per group in each panel. Serial one-way ANOVA, Kruskal-Wallis multiple comparison test were used for data analysis * and ** denote p values of <0.05 and <0.01, respectively. Time 0 indicates uninfected animals.

### Heme worsens lung inflammation and viral clearance in HCoV-NL63 pneumonia

Based on the responses of human lung biopsies to NL63 and heme (Figure 1), we tested the hypothesis that extracellular heme influences inflammatory responses to coronaviruses, thereby worsening lung injury during the infection *in vivo*. On days 4 and 6 of the infection, animals infected with HCoV-NL63 and challenged with intrapulmonary heme had higher concentrations of TNF and IL-6, but not IL-1β, in the BAL, as compared to infected mice not challenged with heme, and animals given heme alone (Figure 3). Interferon-stimulated genes, however, were not significantly affected by heme administration (data not shown).

**Figure 3.**
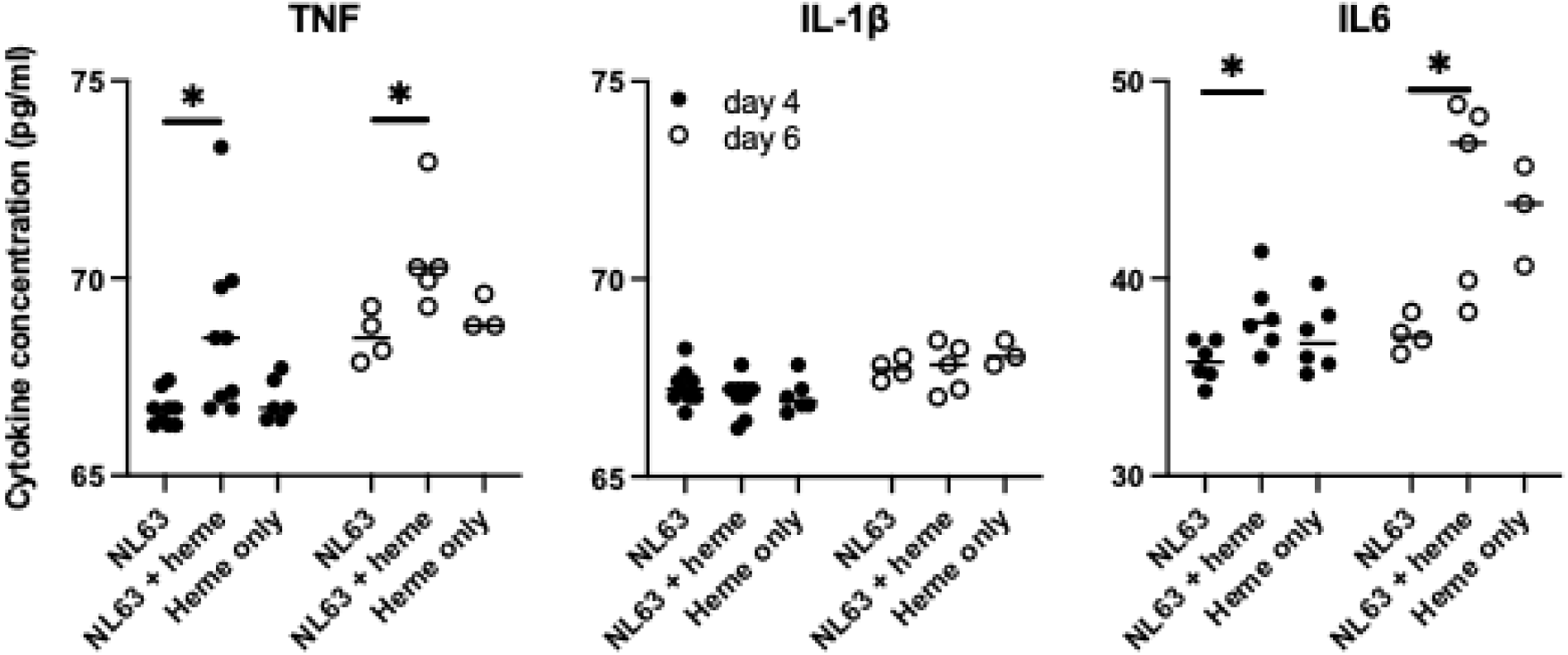
The effects of extracellular heme on inflammatory cytokines in NL63 infected mouse lung. The concentration of Inflammatory cytokines in the BAL from ACE2 mice on day 4 and day 6 with NL63 infection only, heme treatment alone, or both. NL63 was intranasally administered. Mice were given heme through intranasal administration one dose per day depending on the harvest time post infection. For harvest on day 4, heme was introduced on day 1, 2, and 3; For harvest on day 6, heme was introduced on day 3, 4, and 5. Values represent mean ± SEM of n = 3-9 mice per group in each panel. Serial one-way ANOVA, Kruskal-Wallis multiple comparison test were used for data analysis * denotes p values of <0.05.

We next quantified the BAL albumin concentration as a marker of alveolar-capillary barrier permeability [16]. We found that HCoV-NL63 infection alone did not result in leukocyte recruitment to the lungs of animals, whereas administration of intrapulmonary heme resulted in a modest recruitment of recruited macrophages (Figure 4A-B). In contrast, co-administration of heme to infected animals resulted in increased recruitment of neutrophils and macrophages to the lungs associated with increased BAL albumin, indicating impairment of the lung barrier integrity (Figures 4A-C). Lastly, we tested whether heme affects viral load, and found that intrapulmonary challenge with heme resulted in higher expression of HCoV-NL63 N gene on day 6 post infection, as compared to infected mice without heme challenge (Figure 4D), indicating increased viral production or impaired clearance.

**Figure 4.**
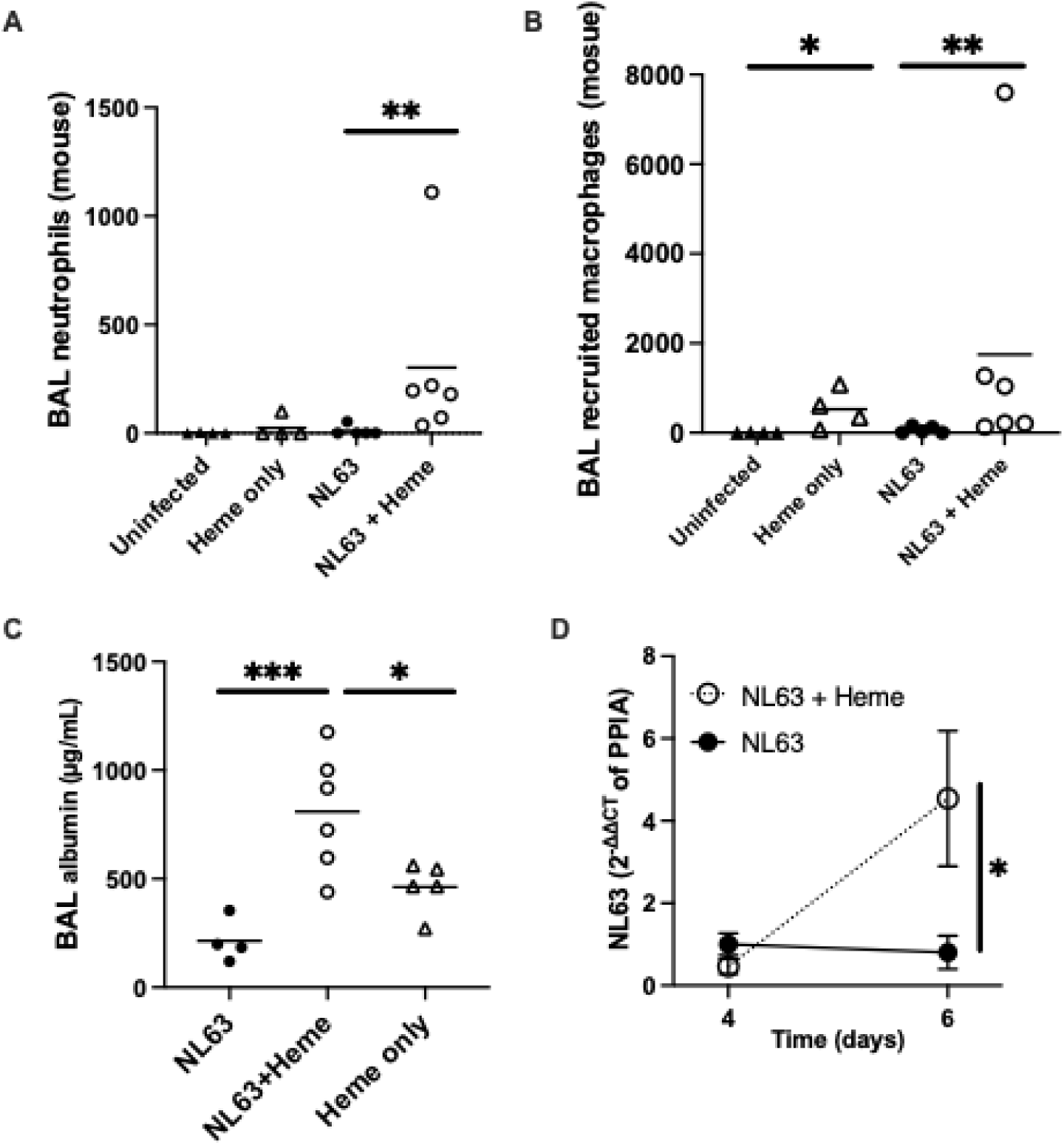
The impact of heme on lung injury and infection caused by NL63. K18-hACE2 mice were intranasally infected with NL63. Mice were given heme through intranasal administration one dose per day depending on the harvest time. For harvest on day 4, heme was introduced on day 1, 2, and 3; For harvest on day 6, heme was introduced on day 3, 4, and 5. (A-B) Absolute number of neutrophils and recruited macrophages in the BAL at day 6 quantified from flow cytometry. (C) Extent of lung injury at day 6, measured as albumin concentration in the BAL fluid. (D) NL63 Viral N-gene expression in the lung normalized to the day 4 NL63 infected animal group. Values represent mean ± SEM of n = 4-8 animals per time point or per group in each panel. Serial one-way ANOVA, Kruskal-Wallis multiple comparison test, and two-way ANOVA were used for data analysis *, **, and *** denote p values of <0.05, <0.01, and <0.001, respectively.

## Discussion

A large body of literature documents the occurrence of intra-alveolar hemorrhage during lung injury: alveolar hemorrhage has been noted as a feature of ARDS since its earliest pathological descriptions [17], as well as in severe pneumonia from diverse microbial etiologies [18]. Hemolysis, or the disintegration of erythrocytes, releases hemoglobin into the extracellular space. If not scavenged by haptoglobin, the heme moiety of extracellular hemoglobin is oxidized and liberated. Heme, the best characterized erythrocyte-derived damage-associated molecular pattern, has diverse and context-dependent effects on the host, including signalling via innate immune receptors, activation of the complement pathway, induction of oxidative injury and, via heme oxygenase-1-mediated metabolism, anti-inflammatory effects [5]. In addition, heme uptake can influence the survival and virulence of pathogens [19]. In viral infections, heme release and metabolism correlates with infection severity [20]. Heme directly binds to several viruses, including SARS-CoV-2 and HIV [6, 21], and has potential mechanistic roles in the pathogenesis of COVID-19, hepatitis C, and HIV [22–24]. Taken together, the prior literature indicates that intra-alveolar hemorrhage and heme release are strongly associated with lung injury, and have the potential to be mechanistically important. The goal of the current study was to assess whether, in the context of a mild lower respiratory tract infection, heme can mediate lung injury.

Primary evidence that causally link erythrocyte-derived alarmins to worsened lung injury is limited to a few publications: In ex vivo precision cut lung slices, administration of high concentrations of heme (>10-fold higher than those used in the current study) was sufficient to induce cytotoxicity [25]. Cell-free hemoglobin increases pulmonary microvascular endothelial permeability in vitro and intravascular (rather than intra-alveolar) administration of cell-free hemoglobin promotes lung injury in isolated and perfused human lungs [26] and in a murine model of sepsis [27]. Both patients and mice with a genetic variant of haptoglobin that is less effective in scavenging extracellular hemoglobin are more susceptible to lung injury during sepsis [28]. In a mouse model of neutropenic invasive aspergillosis, a fungal pneumonia with prominent pulmonary hemorrhage, intrapulmonary administration of exogenous heme or genetic deletion of the heme scavenger, hemopexin, both result in enhanced fungal growth and, independently, worsened lung injury [29, 30]. Our study adds to this literature by showing that, both in ex vivo human lung tissues and a mouse model of infection with a low virulence virus, physiologically relevant concentrations of heme increase the expression of inflammatory cytokines and, in the context of the animal model, caused greater lung inflammation, alveolar barrier disruption, and viral replication.

HCoV-NL63, an alpha coronavirus, was identified in 2004 in an infant with bronchiolitis and seven other individuals with various respiratory infections [31]. HCoV-NL63 most often causes seasonal upper respiratory tract infections in children under the age of two and, less often, pneumonia in children, the elderly, and immunocompromised hosts [32–34]. Most studies on coronavirus biology in general, and HCoV-NL63 in particular, have used infections of cell lines as model systems. These systems have the benefits of cost-effectiveness, reproducibility, and ease of manipulation, but are limited in their applicability to human infections by their lack of three-dimensional structure and the complexity resulting from interactions between multiple heterogeneous cell populations over time [35]. In the current work, we sought to overcome these limitations using ex vivo infections of human lung tissues and animal studies.

For ex vivo studies, we utilized a previously described cryopreserved biobank of human lung tissue [12, 13]. Its key feature is the use of newer cryopreservatives that combine extracellular macromolecule cryoprotectants and non-toxic cell-permeant small molecules, which maintains the viability and structural integrity of the tissues, and allows for repeat testing on tissues from a given donor [36]. We previously reported that, compared to freshly isolated tissue from the same donor, these samples retain 85-90% viability in most major cell populations after recovery from cryopreservation, and can be reproducibly infected by SARS-CoV-2 and HCoV-OC43 [13]. To our knowledge, the current manuscript is the first to use ex vivo infection of human lung tissues with HCoV-NL63 as a model system. For in vivo infection, we utilized the K18-hACE2 transgenic mice that has been used widely as a model of SARS-CoV-2 infection. Animal models of HCoV-NL63 infection have been published in three prior manuscripts to our knowledge: one using an adenoviral vector to express human ACE2 in the murine lung epithelium [37], and two using the K18-hACE2 animal model [38, 39]. In our hands, the murine infection was mild in extent, similar to most human infections, consistent with the thorough characterization in [38].

An unexpected finding in our study were the several differences in the effect of heme between the human and animal infections: specifically, the presence of heme attenuated the expression of some interferon-stimulated genes and increased the expression of IL-1 in ex vivo human lung tissues without affecting viral replication. Conversely, heme did not affect interferon-stimulated genes or IL-1 but resulted in increased expression of TNF and IL-6 and increased lung viral burden, in experimental animals. Several potentially overlapping factors may explain these differences: apart from the intrinsic differences between murine and human tissues, the human ex vivo model is limited to the first 48h of the infection, and necessarily does not incorporate recruited immune cells. Another explanation may involve the number of ciliated airway epithelial cells, the primary target of HCoV-NL63 infection [40]: we previously reported that loss of cells during freeze-thaw cycle in the human tissue disproportionately affected non-alveolar epithelial cells including ciliated cells [13]. In contrast, the keratin-18 promoter extends human ACE2 expression to most lung epithelial cell populations extending beyond ciliated cells [40], hence rendering a larger population of cells susceptible to the infection. Finally, the differences between the murine and human infection systems may be related to human donor characteristics such as age, co-morbidities, and smoking history. Regarding age in particular, HCoV-NL63 disproportionately affects human infants and toddlers. We found a similar pattern in K18-hACE2 transgenic mice, wherein animals over 10 weeks of age were resistant to the infection (data not shown). In contrast, our human lung donors were adults, and had a number of comorbidities that may have influenced their response to the infection.

In conclusion, we report that in models of pulmonary infection with the low virulence coronavirus HCoV-NL63, the presence of extracellular heme impairs interferon-stimulated gene expression and enhances IL-1 expression in ex vivo human lung infections, and promotes TNF and IL-6 expression, mediates more severe lung inflammation and barrier disruption, and impaired viral clearance in a murine infection model. Taken together with the prior literature, this work supports a general framework wherein severe lung injury results in intra-pulmonary hemorrhage and release of erythrocyte-associated alarmins, such as heme, promoting further injury and intra-alveolar hemorrhage, in a detrimental amplification loop.

## Author contributions

Conception and design: GQ, MAS, BM

Data collection: GQ, FTL, AVL

Analysis and interpretation: GQ, MAS, BM

Drafting the manuscript: GQ, BM

Critical revision: All authors

Final approval of the version submitted: all authors.

## Acknowledgements

This work was supported by NIH grants R01HL169979 and R01AI135128.

---

**Supplemental Table 1.** Demographic and clinical data of lung tissue donors.

|  | **Donor 1** | **Donor 2** | **Donor 3** | **Donor 4** |
|---|---|---|---|---|
| **Sex** | Male | Female | Female | Female |
| **Age** | 66 | 58 | 59 | 74 |
| **Smoking** | Past | Active | Past | Past |
| **Self-reported race** | White | White | Black | White |
| **Self-reported ethnicity** | Non-hispanic | Non-hispanic | Non-hispanic | Non-hispanic |
| **Body mass index** | 22 | 37 | 35 | 21 |
| **Blood group** | A+ | A+ | A+ | O+ |
| **Reason for lung resection** | Lung cancer | Lung cancer | Lung cancer | Lung cancer |
| **Comorbidities** | Chronic kidney disease, hypertension | Type II diabetes mellitus, hypertension | Chronic obstructive pulmonary disease, type II diabetes mellitus, chronic kidney disease, hypertension | Chronic kidney disease, hypertension |

**Supplemental Table 2.**
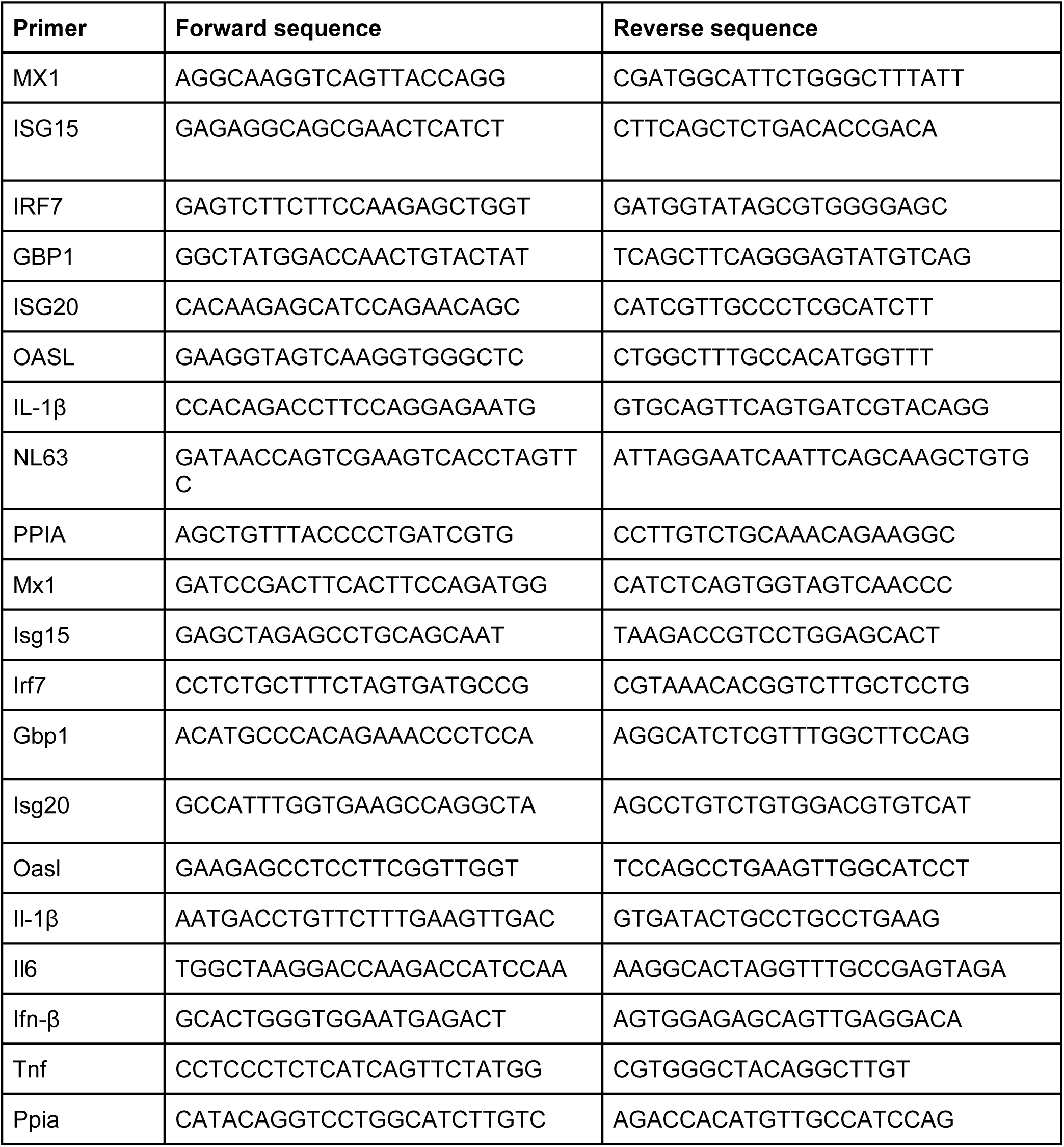
The sequence of human and mouse forward and reverse primers.

**Supplemental Figure 1.**
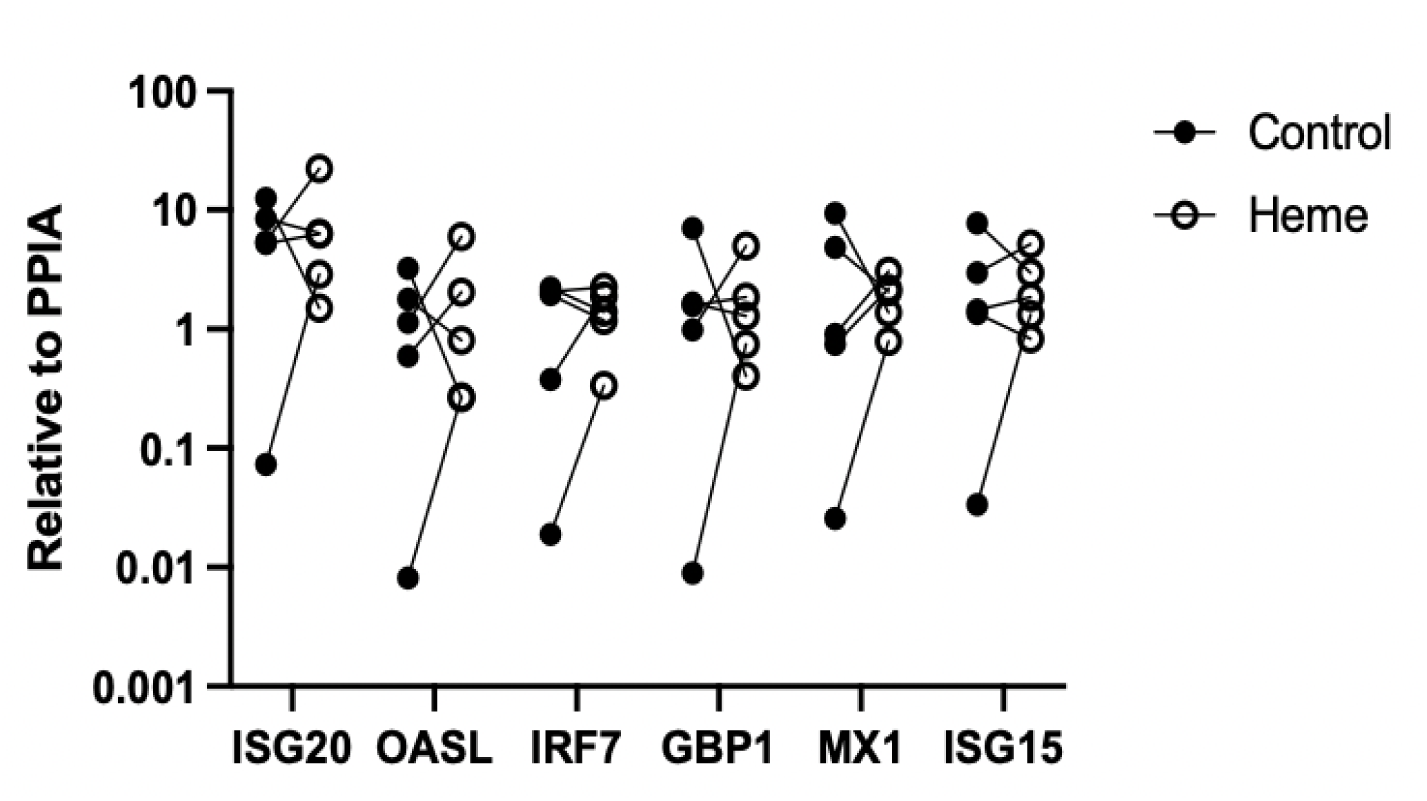
The effects of heme on type 1 interferon-stimulated genes in human lung microtissues. The lung tissue was cultured for 48 hours with or without co-culturing with heme (10µM) during the last 12 hours. All gene expressions were relative to the housekeeping gene, PPIA. Each line presents a donor. All of the controls and treatments were performed duplicates.

**Supplemental Figure 2.**
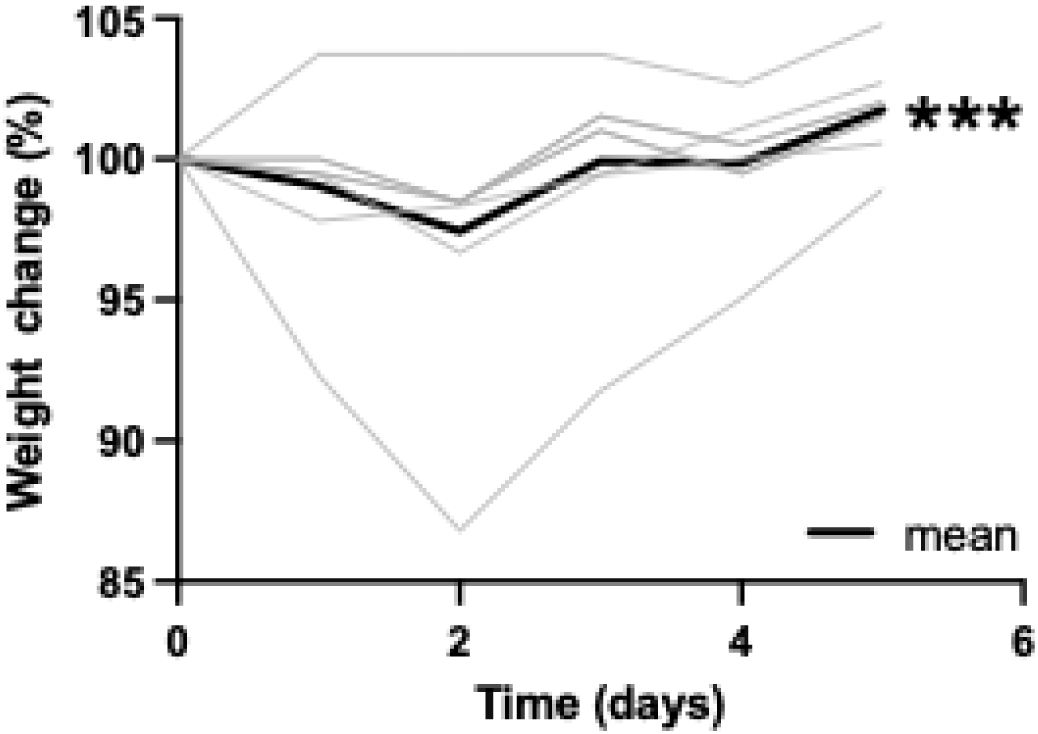
The weight change of K18-hACE2 mice during NL63 infection. K18-hACE2 mice were intranasally infected with 1.8 × 10^8^ TCID50 of NL63. All mice were weighted at the same time of each day. Values represent mean ± SEM of n = 8 animals per time point. Friedman test was used for data analysis *** denote p values of <0.001 for change over time.

**Supplemental Figure 3.**
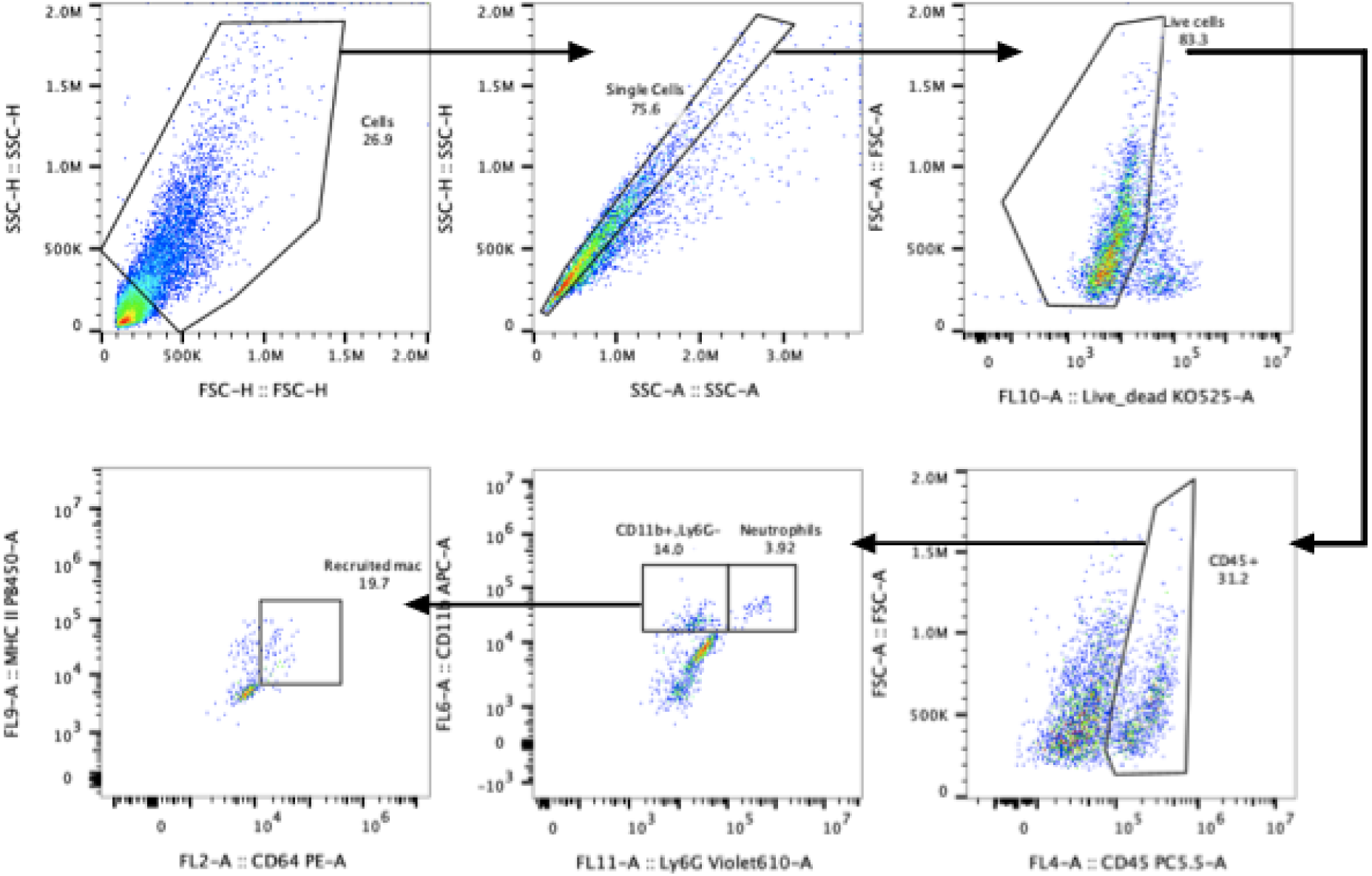
Gating strategy of lung flow cytometry. Representative flow cytometry panels the gating strategy of the cell population from bronchoalveolar lavage fluid. Cells were first gated on live, single, CD45+ cells, followed by designation of CD11b^+^ Ly6G^+^ cells as neutrophils, and CD11b^+^ MHC II^-^ CD64^+^ cells as recruited macrophages.

## Notes

The authors have declared that no conflicts of interest exist.

### Competing Interest Statement

The authors have declared no competing interest.

